# Quantitative Measurement of Three-Dimensional Microvascular Displacement and Regional Deformation in Longitudinal Two-Photon Imaging in Mice

**DOI:** 10.64898/2026.12.08.772199

**Authors:** Yusef Jondiah, Moeed Khokhar, Kevin Mol, Paul Bloemen, Inge Mulder, Ed van Bavel

**Affiliations:** Department of Biomedical Engineering and Physics, Amsterdam University Medical Center, University of Amsterdam, Meibergdreef 9, 1105 AZ Amsterdam, The Netherlands; Amsterdam Neuroscience, Amsterdam UMC, Meibergdreef 9, 1105 AZ Amsterdam, The Netherlands; Amsterdam Cardiovascular Sciences, Amsterdam UMC, Meibergdreef 9, 1105 AZ Amsterdam, The Netherlands

**Keywords:** Mouse, two-photon microscopy, cranial window, image registration, microvasculature, displacement, 3D tissue deformation

## Abstract

**Background:** Local tissue deformation complicates longitudinal microscopy and may contribute to pathology in conditions like ischemic stroke. We developed a workflow to quantify 3D microvascular displacement and regional deformation in longitudinal two-photon imaging through cranial windows.

**New Method:** The workflow combines rigid alignment with signed-distance-field-guided diffeomorphic Demons registration. Displacement fields and Jacobian determinants (computed after Gaussian smoothing of displacement components at σ = 22 μm) quantify local motion and volume change. We validated performance using synthetic ground-truth deformations and applied it to eight regions of interest from five mice over four consecutive days.

**Results:** In synthetic validation across the full supported region, displacement-component root-mean-square errors (RMSE) were 0.645–0.857 μm (concordance correlation coefficients: 0.919–0.956). At σ = 22 μm, Jacobian RMSE was 0.0258 (concordance: 0.938). In longitudinal in vivo data, median Dice overlap rose from 0.250 before registration to 0.617 after rigid alignment and 0.845 after combined registration. Median residual displacements were 3.59–4.67 μm without significant interval differences. Mean Jacobians remained near unity despite local heterogeneity, and cumulative displacement was lower than the consecutive root-sum-square benchmark.

**Comparison with Existing Methods:** Unlike vascular analysis tools focused on static morphology or network remodeling, and unlike rigid registration alone, this workflow captures continuous, non-rigid 3D microvascular displacement and regional volumetric strain across sessions.

**Conclusions:** This workflow improves longitudinal vascular alignment and quantifies microscale deformation beyond rigid correction, providing a validated basis for studying tissue mechanics in disease models.

## 1. Introduction

The brain is a deformable tissue, continuously exposed to mechanical forces arising from physiological processes and pathological conditions. Changes in vascular diameter and pressure, movement of fluid between tissue compartments, and external forces can all affect the position and shape of brain tissue. Under pathological conditions, these changes may become more pronounced. In ischemic stroke, for example, disruption of ion and water homeostasis can lead to cellular swelling and accumulation of fluid (edema) in the brain (Mestre et al., 2020; Stokum et al., 2023).

Post-ischemic cerebral edema can cause tissue swelling, displacement of surrounding structures, and increased intracranial pressure. These changes may contribute to secondary tissue injury and adversely affect clinical outcomes. Clinical studies using computed tomography (CT) or magnetic resonance imaging (MRI) have associated measures of edema and tissue displacement, including cerebrospinal fluid displacement and midline shift, with poor outcome after ischemic stroke (Bui et al., 2024; Geest et al., 2024). Brain swelling and deformation also occur in other conditions, including traumatic brain injury and intracerebral hemorrhage.

Characterization of brain swelling and deformation has largely relied on clinical imaging techniques such as CT and MRI. These techniques provide information on tissue changes and displacement at the macroscopic scale. Their spatial resolution, however, limits the assessment of deformation around individual (micro-)vessels and neighboring tissue structures. At this scale, deformation may be spatially heterogeneous, with some regions expanding or compressing while others are displaced or sheared. Computational models have suggested that swelling in one region can deform and compress surrounding tissue, although the local mechanical effects remain difficult to measure experimentally (Chen et al., 2024).

Local mechanical changes may have consequences for tissue function. The cerebral microvasculature forms a dense three-dimensional network embedded within the brain and supports the delivery of oxygen and nutrients. Changes in the geometry of this network or its surrounding tissue may affect local microvascular or cellular function. In a mouse model of brain edema, changes in astrocytic water handling were associated with altered capillary blood flow regulation (Bordoni et al., 2023). The extent to which local tissue deformation contributes to such changes remains to be established.

*In vivo* two-photon microscopy through a chronic cranial window provides an opportunity to study these processes at the scale of individual microvessels. Previous studies have used two-photon imaging to examine local tissue displacement during physiological vascular responses and around cerebral microhemorrhages (Faakye et al., 2023; Kedarasetti et al., 2020). Longitudinal imaging has also been used to quantify changes in cortical microvascular network organization after stroke, although the contribution of tissue deformation to these changes remains uncertain (Mihelic et al., 2024). Together, these studies support the need for methods to characterize the spatial distribution of local displacement and deformation across three-dimensional image volumes and repeated imaging sessions.

The primary purpose of this study was therefore to develop and validate a method for three-dimensional quantification of microscale displacement and deformation from serial two-photon images of the cerebral microvasculature in mice equipped with a chronic cranial window. The secondary purpose was to determine the extent and nature of local changes in the vascular bed in the mouse cortex over repeated imaging sessions, in the absence of an additional experimental intervention or induced pathology.

## 2. Materials and Methods

### 2.1 Chronic Cranial Window Implantation

Longitudinal imaging was performed in mice with a C57BL/6J background. Chronic optical access to the cerebral cortex at the MCA territory was established using the cranial-window preparation described previously (Khokhar et al., 2026). Briefly, anesthesia was induced with isoflurane (3-4% induction, maintenance at 1.5–2% in 30% O_2_ and 70% surgical air). Analgesia was given systemically (Carprofen, 5 mg/kg) and local (Ropivacaine, 3 mg/kg), skin was removed and a circular region of skull (∼4 mm diameter) was removed and replaced with a glass coverslip. A headbar was fixed onto the skull to allow fixation of the head during imaging sessions. Baseline imaging (day 1) was performed the day after cranial-window surgery; subsequent imaging sessions were performed on day 2, 3, and 4.

All animal procedures followed the Guide for the Care and Use of Laboratory Animals and were performed under license AVD11400202316817 from the Central Committee on Animal Experiments of the Netherlands. Animals were housed with their littermates in accordance with institutional guidelines and had *ad libitum* access to food and water. Experiments were conducted in accordance with the Animal Research Reporting of *In Vivo* Experiments (ARRIVE) guidelines.

### 2.2 *In Vivo* Two-Photon Laser Scanning Microscopy

The vascular lumen was visualized by intravenous administration of fluorescein isothiocyanate-conjugated dextran (FITC-dextran; 77 kDa; 10 µM; 25 mg/kg) before each imaging session. Three-dimensional image stacks were acquired using a Leica SP8 microscope (Leica Microsystems, Wetzlar, Germany) equipped with an InSight DeepSee dual infrared laser (Spectra-Physics) and a 25× water-immersion objective (HC FLUOTAR L, numerical aperture 0.95; Leica Microsystems). The multiphoton laser was set to 920 nm and fluorescence was collected using a hybrid detector (HyD-RLD 2). Scans were acquired at 1024 × 1024 pixels in the lateral plane. Native voxel dimensions were 0.346 × 0.346 × 1 µm along the x, y, and z axes, respectively, corresponding to a field of view of ∼355 × 355 µm. Individual stacks typically contained approximately 250– 400 slices and covered 250–400 µm of cortical depth.

The longitudinal dataset was designed to characterize local changes in the cerebral microvascular network during the early period after cranial-window implantation.

It provided a biological test case for the deformation framework under realistic variation in animal positioning, imaging depth, signal quality, and local vascular appearance between sessions.

### 2.3 Overview of the pipeline for deformation analysis

Characterizing local displacement and deformation across imaging sessions requires structures that can be re-identified and used as markers of position. The dense cerebral microvascular network provides a distributed set of structures visible throughout the imaged cortical volume. We therefore used the vascular network to guide the analysis. Because vessels may also change diameter, remodel, or become less visible between sessions, the estimated displacement field should be interpreted as vascular-supported deformation.

The analysis consisted of vascular segmentation, rigid registration, and non-rigid registration. First, the three-dimensional vascular images were segmented to obtain binary vessel masks. These masks were converted into signed distance fields, which describe the distance from vessel boundaries and provide spatial information around the segmented network. Rigid registration was used to account for global translations and rotations between imaging sessions. Non-rigid registration of the distance fields was then used to estimate the remaining local displacement.

The resulting displacement field was used to calculate displacement magnitudes and Jacobian determinants. The Jacobian determinant provides an estimate of local volume change associated with the transformation. We evaluated displacement and Jacobian recovery using synthetic ground-truth deformations before applying the workflow to longitudinal cranial-window images.

### 2.4 Image preprocessing

Each image stack was processed independently using percentile-based intensity normalization. Intensities below the 0.5^th^ and above the 99.8^th^ percentile were clipped to these limits, and the resulting intensity range was linearly mapped to 0–1.

Following normalization, image stacks were resampled to an isotropic spacing of 1 µm using linear interpolation with anti-aliasing, mapped to intensities 0–255, rounded and stored as 8-bit TIFF images for subsequent vessel segmentation.

### 2.5 Vessel segmentation

The cerebral microvasculature was segmented using the Pixel Classification workflow in ilastik (version 1.4.2, ilastik developers, www.ilastik.org; (Berg et al., 2019)), which trains a Random Forest on sparse manual annotations and multiscale image features for voxel-wise classification. Two label classes were defined: vascular lumen and background. Training annotations included vessels of varying diameter and signal intensity, including low-contrast capillaries, as well as representative non-vascular regions. Training proceeded iteratively, with additional annotations at sites of misclassification.

A single classifier was trained on four representative volumes selected from different animals and imaging days, capturing the expected variability in vascular architecture, fluorescence intensity, imaging depth, and image quality. This classifier was subsequently applied to all volumes used for synthetic validation and longitudinal analysis, avoiding dataset-specific retraining across animals or time points. The trained Random Forest produced voxel-wise predictions for the vessel and background classes.

### 2.6 Distance-field registration and local deformation analysis

To quantify three-dimensional tissue deformation, binary masks were converted into continuous signed distance fields using Euclidean distance transform (Maurer et al., 2003). Signed distances were computed in physical units (*µm)*, with negative values within the vessel lumen, positive values in extravascular space, and zero at the vessel boundary. Signed-distance fields were clipped to −10 to 10 µm and rescaled [−1, 1]. Clipping limited spatial variation in the distance fields to locations near vessel boundaries, reducing the influence of distant nonvascular regions. The clipping distance was selected following synthetic ground-truth parameter screening (Supplementary Table 1).

Registration was conducted in two stages: global rigid alignment was performed using a 6-degree-of-freedom rigid Euler transform initialized from image centers and optimized via correlation-driven regular-step gradient descent across a 3-level multi-resolution pyramid.

Residual non-rigid deformation was then estimated using multi-resolution Diffeomorphic Demons registration (Vercauteren et al., 2009). The transform was initialized from the rigid alignment, regularized with Gaussian filtering (sigma = 1 voxel), and bounded by a maximum displacement step of 1 µm per iteration to prevent unphysical topological singularities. This transform (C) might re-introduce a small rigid component (R) (Equation 1). To strictly isolate intrinsic tissue motion (N), the residual non-rigid field was decoupled from the combined transformation via inverse rigid composition

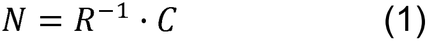

Local non-rigid displacement magnitude was quantified along Cartesian axes (Eq. 2).

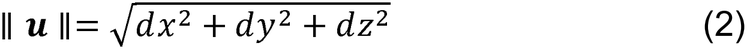

### 2.7 *In silico* Ground-Truth Validation

The analysis pipeline was verified and validated by deforming experimental images with a mathematical ground-truth deformation model from which tissue displacement, strain, and volumetric change could be derived analytically. The model applied a three-dimensional radial warp centered on the image center. Radial displacement was defined as:

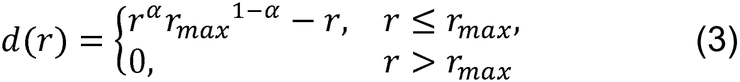

Here (*r*) is the distance from the image center, *d*(*r*) is the signed radial displacement, (α) controls the deformation profile, and (*r*_*max*_) defines its spatial extent. We used (*r*_*max*_ = 150 µm) and (α = 1.2) , producing inward displacement with a maximum magnitude of approximately 10 µm at a radial distance of approximately 60 µm.

Performance was benchmarked across the vascular volume using the Pearson correlation coefficient (*r*); Lin’s concordance correlation coefficient (CCC, Eq.4) (Lin, 1989); Root mean squared error (RMSE, Eq.5); and the Dice similarity coefficient (DSC) between the baseline mask *V*_*F*_ and registered mask *V*_*R*_ (Eq.6). Where *ρ* is Pearson’s correlation coefficient between the estimated and ground-truth values, *µ* is the mean, and *σ* is the standard deviation. The subscripts “est” and “GT” refer to the estimated and ground-truth values, respectively.

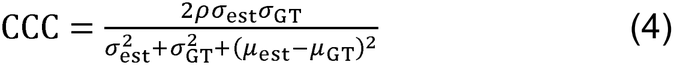

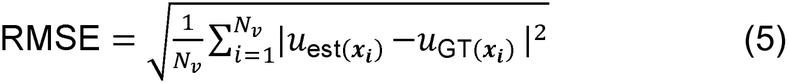

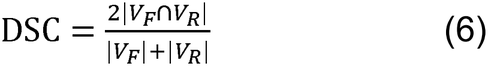

### 2.8 Local Tissue Volume and Jacobian Determinant Optimization

The continuous deformation field *u*(*x*) = [*u*_*x*_,*u*_*y*_,*u*_*z*_]^T^ defines the spatial mapping *y*= *x + u*(*x*) from baseline to follow-up coordinates. The local deformation gradient tensor *F*(*x*) is given by (Eq.7):

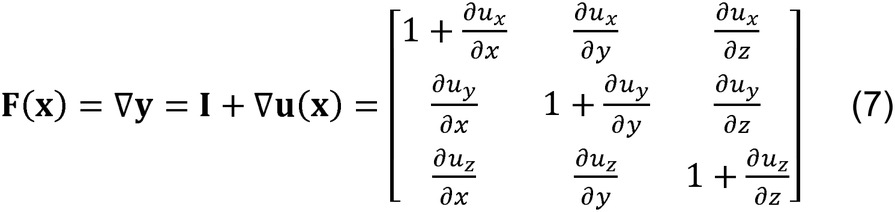

The local volumetric change is measured by the Jacobian determinant *J*(*x*) = *det*(*F*(*x*)). A value of *J*(*x*) =1 denotes local volume preservation; *J*(*x*) *>*1 signifies local volumetric tissue expansion; and 0*< J*(*x*) *<*1 denotes local tissue compression. *J*(*x*) ≤ 0 indicates non-physical singularities or topological folding.

Because spatial differentiation amplifies high-frequency noise, computing derivatives directly on unsmoothed displacement fields produces numerical artifacts in *J*(*x*). To match the longitudinal analysis, both the estimated and ground-truth displacement fields were smoothed component-wise using a Gaussian filter (σ = 22 µm) prior to computing *J*_est_ and *J*_GT_ with the same spatial derivative operator.

To prevent arbitrary classification of biological volume changes, parenchymal deformation categories (compression, isochoric volume preservation, and expansion) were defined based on the empirical 95% error distribution of the in silico ground-truth experiment. Specifically, let *e*_2.5_ *and e*_97.5_ denote the 2.5^th^ *and* 97.5^th^ percentiles of the estimation error (Δ*J* = *J*_est_ − *J*_GT_) under the optimal smoothing scale. Voxels were categorized as:

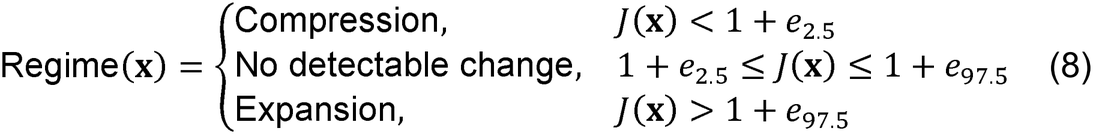

Experimental values below the lower bound or above the upper bound of the validation-derived 95% uncertainty interval were classified as detectable local compression or expansion, respectively.

### 2.9 Longitudinal *in vivo* image analyses

Longitudinal *in vivo* datasets were acquired from mice (N=5, females, age range 10-12 weeks) over four consecutive imaging days comprising a total of (n = 8) regions of interest (ROIs), which were analyzed using ROI-level summaries. Because multiple ROIs originated from the same mouse, ROI-level inference was considered exploratory, and mouse-level summaries were analyzed as sensitivity analyses. Longitudinal displacement was evaluated using two complementary comparison schemes: Cumulative displacement, in which each follow-up session was registered to the Day 1 baseline, and consecutive displacement, in which displacement was assessed between successive sessions. For each registration, the voxel-wise displacement magnitude was summarized by its median [IQR] within each ROI. For descriptive mouse-level summaries, the median was calculated across all available ROIs.

### 2.10 Directionality of tissue displacement

To further characterize the directionality of tissue deformation, we compared the cumulative displacement magnitudes between days 1 and 4 with the displacements measured between consecutive days. In the absence of directional correlations between successive displacement vectors, the expected cumulative displacement magnitude can be approximated by the root sum of squared consecutive displacement magnitudes using directionality index *T* (µm); Eq.9).

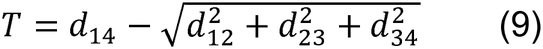

Where (*d*_14_) represents the magnitude of the cumulative displacement between days 1 and 4, and (*d*_12_), (*d*_23_), and (*d*_34_) represent the displacement magnitudes between consecutive imaging days.

Positive *T* values indicate directional persistence, where successive displacements tend to reinforce one another, resulting in greater cumulative displacement than expected from the root sum of squares. Values near zero indicate no net directional alignment relative to this reference, whereas negative values indicate opposing displacement components or partial return towards earlier positions. Negative values do not necessarily imply full elastic recovery, but they do suggest partial cancelation.

The directionality index was calculated at each tracked location within individual ROI. Values were then summarized at the ROI level and aggregated within each mouse to obtain mouse-level estimates, avoiding the treatment of individual spatial locations or ROIs as independent biological replicates.

### 2.11 Statistical analysis

ROIs were analyzed across four imaging sessions. Analyses used ROI-level summaries; voxels were not treated as independent biological replicates. Displacement was summarized as the median voxelwise displacement magnitude within each ROI, and Jacobian categories as percentages of valid ROI voxels. Dice coefficients were summarized across registration comparisons within each ROI. Group data are presented as median and interquartile range (IQR) or mean ± standard deviation (SD), as indicated. Mouse-level summaries were analyzed as sensitivity analyses to assess the influence of multiple ROIs from the same mouse.

Friedman tests assessed differences across registration stages, imaging days and intervals, as applicable. Specified paired comparisons used two-sided exact Wilcoxon signed-rank tests. Displacement magnitudes were compared with zero using one-sided exact sign tests; these tests assess positive estimated displacement rather than displacement exceeding measurement noise.

The displacement-pattern metric was calculated at each valid voxel as (Equation 9) evaluated at corresponding tracked locations. Both mean and median T were calculated within each ROI. ROI mean T was the primary reported summary and was compared with zero using a two-sided exact Wilcoxon signed-rank test. Median T was analyzed as a sensitivity outcome, with Holm correction applied jointly to the mean- and median-T tests. Additional sensitivity analyses used mouse-level summaries.

Jacobian determinants were calculated after Gaussian smoothing of the displacement components at σ = 22 µm. The selected calibration limits defined compression as *J <* 0.95, expansion as *J >* 1.08, and intermediate values as “no detectable change”. Category percentages were compared with nominal benchmarks of 2.5% for each tail and 5% for their combined percentage using two-sided exact Wilcoxon signed-rank tests. Segmented vessel volume and deformation-derived volume of a common tracked region were analyzed separately across imaging days and intervals and are reported in the supplementary analyses.

Holm correction was applied within defined test families, including the three interval-specific benchmark comparisons for each Jacobian outcome and registration series. Adjusted p-values below 0.05 were considered statistically significant. ROI-level inference was considered exploratory because ROIs were nested within mice.

Image processing, registration, validation, and statistical analyses were performed using Python 3.10; software dependencies, analysis parameters and instructions for reproducing the results are provided in the accompanying code repository.

### 2.12 Code and Data availability

Raw longitudinal two-photon image stacks are available from the corresponding author upon reasonable request due to file size. Analysis code, configuration files, software dependencies, and reproduction are available at https://github.com/yusefjondiah-create/3d_microvascular_displacement.

### 2.13 SUPPLEMENTAL MATERIAL

Supplemental Table 1 and Supplemental Videos S1–S3: DOI: 10.17632/xf23xvxzs6.1

## 3. Results

Repeated two-photon imaging through chronic cranial windows revealed both global offsets and local differences in vascular alignment between sessions (Figure 1). Distance maps of the segmented images provided the input for rigid and subsequent nonrigid registration. Rigid alignment improved correspondence of the larger vessels, while the boxed regions retained local offsets around vessel branches and neighboring microvascular segments. The Dice similarity coefficient increased from 0.174 before registration to 0.669 after rigid alignment.

**Figure 1.**
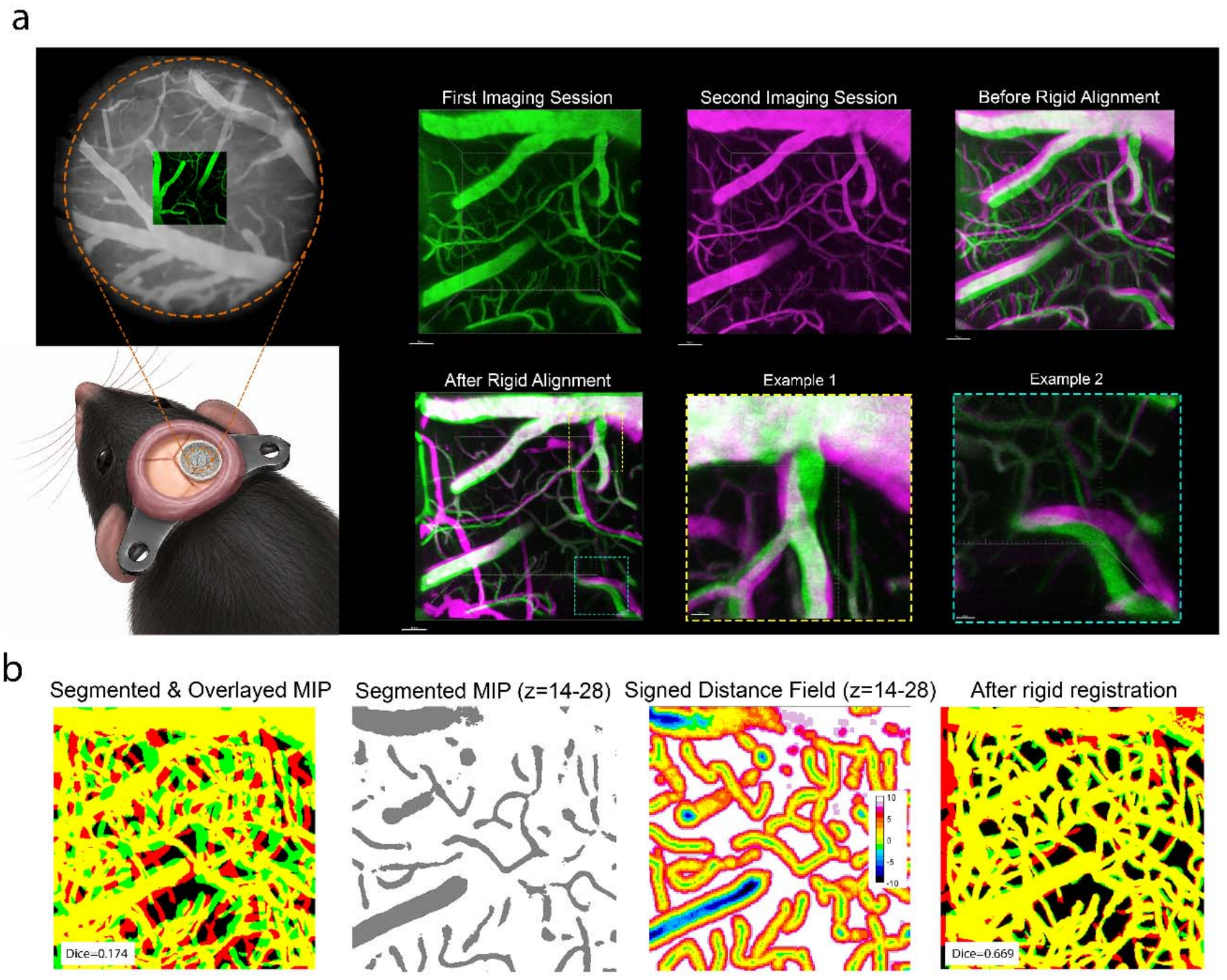
: Distance-field registration framework of *in vivo* longitudinal two-photon imaging of the cerebral microvasculature. **(a)** Experimental setup. Left: Schematic illustration and macroscopic view of the vascular network visible via a chronic cranial window (4.0 mm diameter) implanted over the mouse somatosensory cortex, with inserted square indicating the high-resolution two-photon field of view (FOV; green = intraluminal FITC dye). Top right: Maximum intensity projections (MIPs) of microvascular stacks acquired during the first imaging session (green, Day 1) and second imaging session (magenta, Day 2) and their overlay before and after rigid alignment, demonstrating spatial misalignment from animal repositioning and microscope stage shifts. The overlay after 3D rigid alignment demonstrates global correction of bulk translation and rotation. Zoomed-in regions of interest (region 1, yellow dashed box; *region* 2, cyan dashed box) highlight localized residual capillary misalignments. **(b)** Segmented binary microvascular MIP (z = 14-28 µm) with corresponding 3D signed distance field map. Quantitative overlap improvement following rigid alignment. Segmented microvascular MIP overlays showing baseline (green) and follow-up (red) with overlap in yellow. Before rigid alignment (Dice = 0.174) and after rigid alignment (Dice = 0.669), show marked improvement in global vascular coincidence.

### 1. Workflow validation using ground-truth deformation experiments

A known synthetic deformation was applied to a baseline vascular image to evaluate recovery of the displacement field (Figure 2a). Registration of the fixed and moving signed distance fields increased Dice overlap from approximately 0.89 to 0.98 (Figure 2b). Orthogonal warped-grid views and three-dimensional renderings illustrated the spatially localized recovered displacement field (Figure 2c, Supplementary Video 1). Estimated and ground-truth displacements were compared within the supported moving region (Figure 2d). Agreement was stronger for the lateral components than for the axial component, and magnitude recovery showed lower concordance than the individual components. Within the moving region of the illustrated synthetic dataset, signed X and Y errors were centered close to zero, with mean estimated-minus-GT biases of −0.009 and −0.008 µm, respectively, whereas mean biases were −0.121 µm for Z displacement and −0.131 µm for vector magnitude. The Z-error distribution was broader than the lateral-error distributions (Figure 2e), with 95th percentiles of absolute X, Y, and Z errors of 2.08, 2.21, and 3.20 µm, respectively. Table 1 reports performance across the full supported region, including both moving and stationary locations.

**Figure 2.**
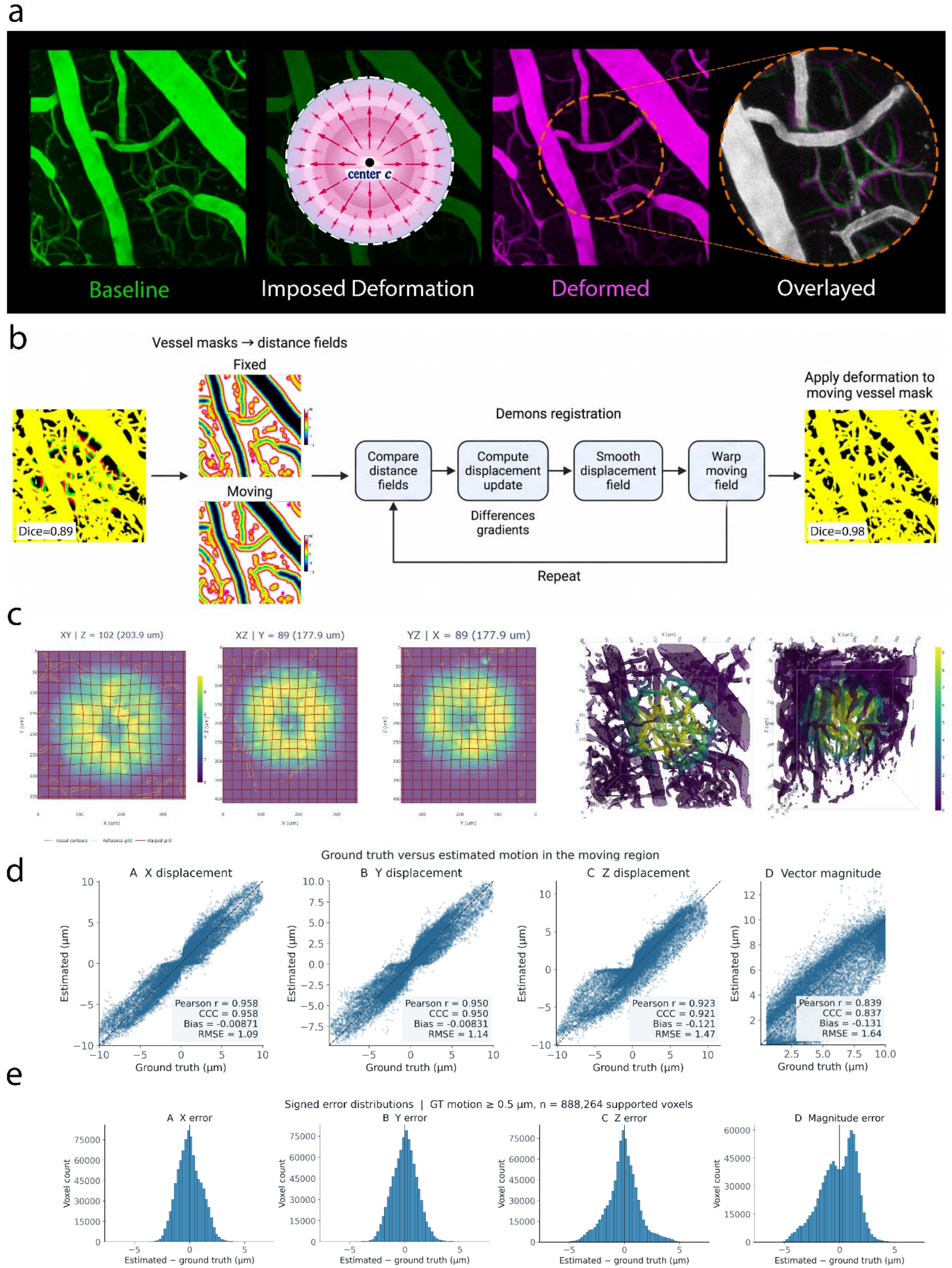
: *In silico* ground-truth validation of three-dimensional non-rigid displacement recovery. **(a)** Synthetic 3D radial deformation model. Example of baseline two-photon vascular stack (green) and imposed synthetic non-rigid deformation (magenta; radial warping R = 150.0 μm, alpha = 1.2). The overlay shows the radial vector displacement field (arrows directed radially inward/outward around center with zoomed-in overlay showing displaced vascular walls). **(b)** Multi-resolution signed-distance Demons registration workflow. Binary masks of baseline and deformed volumes are converted to clamped, normalized signed distance fields. Iterative Demons optimization evaluates distance-field differences and gradients, computes displacement updates, applies Gaussian field regularization (sigma = 1 voxel), and warps the moving field across dyadic pyramid resolutions. **(c)** Spatial distribution of imposed and recovered displacement. Left: Orthogonal cross-sections (XY at Z=102, XZ at Y=89, YZ at X=89) displaying the deformed regular grid and displacement magnitude color map. Right: 3D perspective renderings of the segmented microvascular bed colored by displacement magnitude (0-10 μm). **(d)** Scatter plots of the ground truth versus estimated motion correlation in the perturbed region (r < R) per axis (X, Y, Z) and the vector displacement magnitude. ***(e)*** Histograms are shown for the error in all directions (X, Y, Z), and the magnitude error, showing symmetric error centering around zero and slightly wider tails along the optical depth axis (Z).

**Table 1.** Ground-truth validation performance.

| **Quantity** | **Bias (µm)** | **MAE (µm)** | **RMSE (µm)** | **Pearson r** | **Lin CCC** |
|---|---|---|---|---|---|
| **X** | 0.002 | 0.326 | 0.645 | 0.956 | 0.956 |
| **Y** | -0.001 | 0.337 | 0.671 | 0.947 | 0.947 |
| **Z** | -0.011 | 0.402 | 0.857 | 0.921 | 0.919 |
| **Magnitude** | 0.042 | 0.528 | 0.980 | 0.952 | 0.951 |

Bias = estimated minus ground truth. MAE = Mean Absolute Error. RMSE = Root Mean Square Error. CCC = Lin’s Concordance Correlation Coefficient. Full combined rigid + nonrigid displacement; supported-region results, including moving and stationary supported locations, with finite paired values.

**Table 2.** Jacobian validation across smoothing scales. Ground-truth and estimated displacement components were Gaussian-smoothed before calculating Jacobian determinants.

| **σ (µm)** | **RMSE** | **MAE** | **Pearson r** | **Lin CCC** | **Lower J limit** | **Upper J limit** |
|---|---|---|---|---|---|---|
| **0** | 0.07958 | 0.04076 | 0.6844 | 0.6813 | 0.849264 | 1.200035 |
| **10** | 0.03741 | 0.02084 | 0.9148 | 0.9074 | 0.927788 | 1.110236 |
| **20** | 0.02727 | 0.01537 | 0.9404 | 0.9360 | 0.946636 | 1.086451 |
| **22** | 0.02584 | 0.01450 | 0.9426 | 0.9385 | 0.948727 | 1.082217 |
| **24** | 0.02448 | 0.01366 | 0.9445 | 0.9405 | 0.950863 | 1.078028 |
| **30** | 0.02065 | 0.01134 | 0.9492 | 0.9455 | 0.957893 | 1.065832 |

RMSE, MAE and Jacobian/error-derived limits are dimensionless. Limits = 1 + error percentiles (2.5%, 97.5%); error = recovered J − ground-truth J.

### 2. Spatial smoothing improved Jacobian recovery

Jacobian recovery was less accurate than displacement recovery. Without smoothing, the Jacobian estimates had an RMSE of 0.0796, an MAE of 0.0408, and Lin’s concordance correlation coefficient (CCC) of 0.681 (Figure 3a). The central 95% of estimated-minus-ground-truth errors ranged from −0.151 to +0.200. We therefore evaluated the effect of Gaussian smoothing at scales from σ = 0 to 30 µm (Figure 3b). Increasing the smoothing scale reduced the error magnitude and narrowed the error distribution.

**Figure 3.**
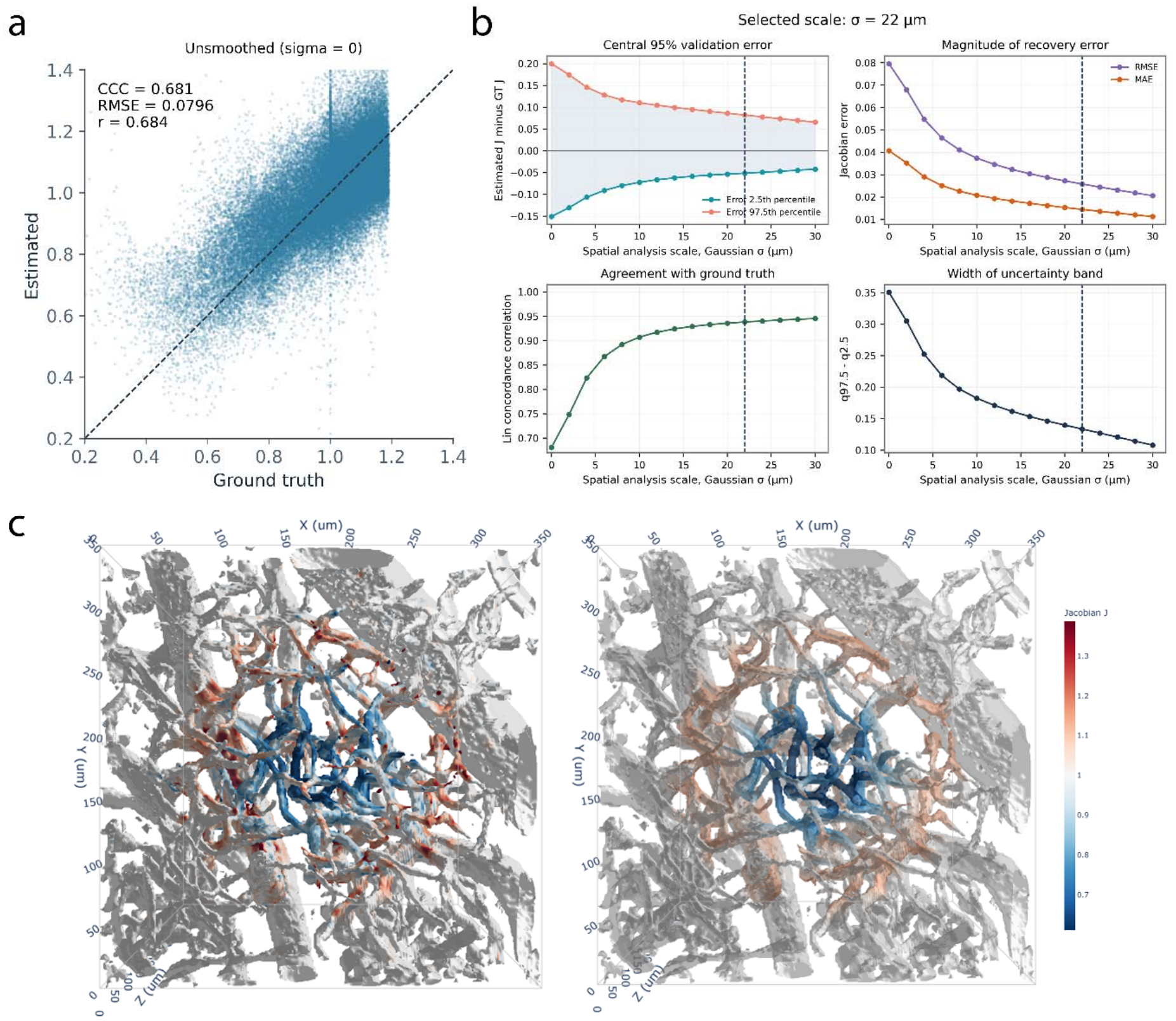
Validation and spatial scale selection for Jacobian analysis. **(a)** Voxelwise comparison of estimated and ground-truth Jacobian determinants before additional spatial smoothing in synthetic dataset. The dashed line indicates perfect agreement. A reproducible sample of 200,000 paired voxels is displayed; CCC, RMSE and Pearson’s r were calculated across all 2,653,625 valid supported interior voxels. **(b)** Effect of Gaussian smoothing of the estimated and ground-truth displacement components, followed by recalculation of their Jacobian determinants, on the 2.5th and 97.5th percentiles of validation error (estimated J minus ground-truth J), root mean square error (RMSE), mean absolute error (MAE), Lin’s concordance correlation coefficient (CCC), and the width of the central 95% error interval. Vertical dashed lines mark the selected working scale, σ = 22 μm. At this scale, the error percentiles were −0.051 and +0.082, yielding calibration-derived J limits of 0.95 and 1.08 after addition to unity. These empirical recovery-error limits are not confidence intervals. **(c)** Representative three-dimensional vascular volume with Jacobian values shown before additional smoothing (left) and after smoothing the displacement components at σ = 22μm and recalculating J (right). Color maps show the continuous Jacobian determinant centered at J = 1 (blue, J < 1; red, J > 1; gray, vascular reference), prior to applying the calibration-derived category limits. µm and recalculating J (right). Color maps show the continuous Jacobian determinant centered at J = 1 (blue, J < 1; red, J > 1; gray, vascular reference), prior to applying the calibration-derived category limits.

At σ = 22 µm, RMSE decreased to 0.0258 and MAE to 0.0145, with Pearson's *r* = 0.943 and Lin's CCC = 0.938. Although concordance and error metrics continued to improve modestly up to σ = 30 µm (CCC = 0.946, RMSE = 0.0207, MAE = 0.0113), these incremental gains were small relative to the accompanying loss of spatial resolution. We therefore selected σ = 22 µm as a practical compromise between derivative noise suppression and regional spatial resolution. Three-dimensional Jacobian renderings illustrated localized regions with values below and above one (Figure 3c).

At σ = 22 µm, the 2.5th and 97.5th percentiles of the calibration errors were −0.05 and +0.08. Accordingly, we defined compression as J < 0.95; no detectable change as 0.95 ≤ J ≤ 1.08; and expansion as J > 1.08. The middle category indicates that the Jacobian fell within the calibration-derived range. It does not establish the absence of biological change.

### 3. Longitudinal datasets show minor morphological changes after window implantation

Repeated imaging over D1–D4 preserved the recognizable vascular structure while revealing session-to-session differences in local alignment, with displacement maps, warped planar grids, and Jacobian renderings showing smooth, spatially heterogeneous displacements along the network (Figure 4, Supplementary Videos 2 and 3).

**Figure 4.**
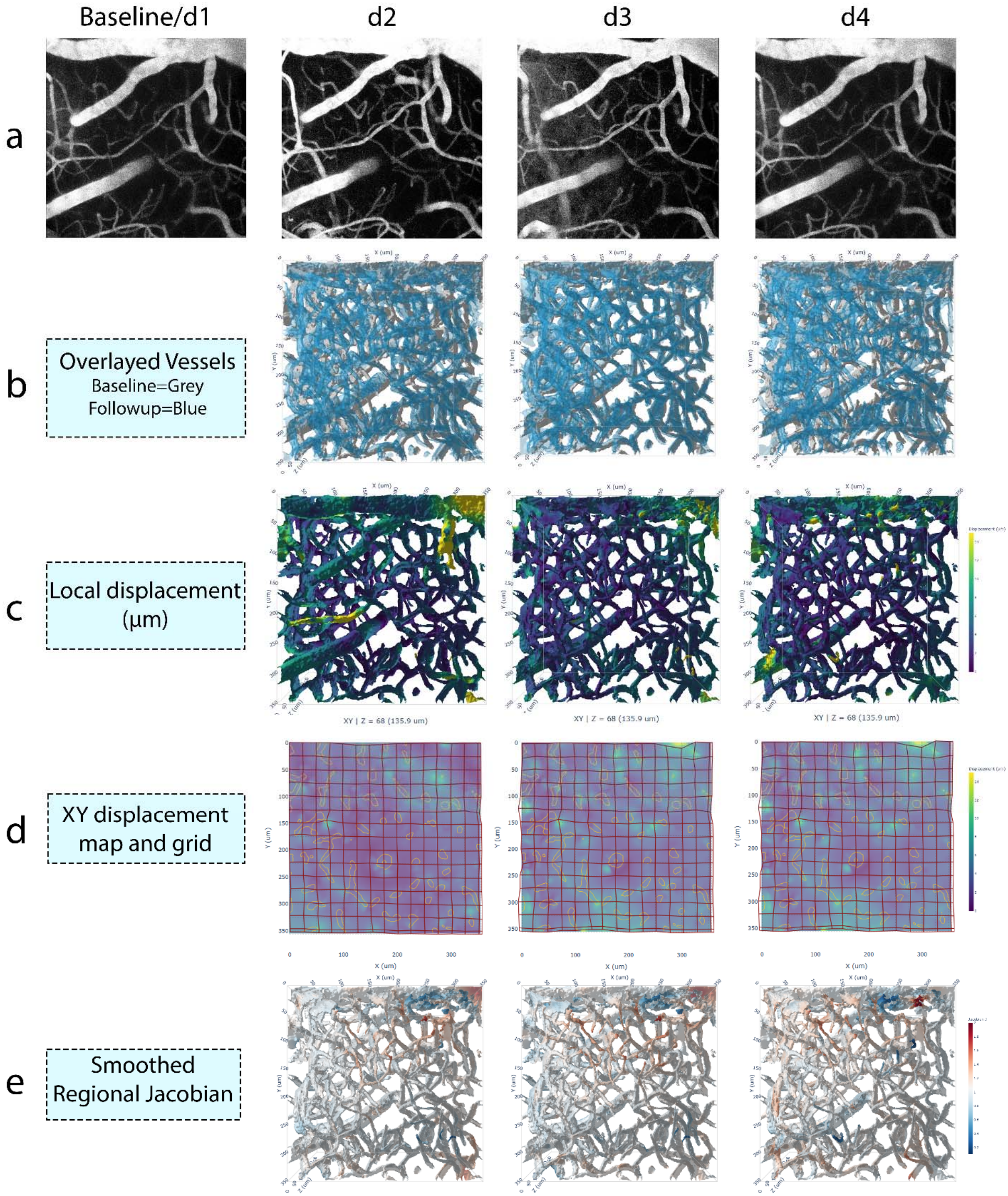
: Longitudinal local microvascular displacement. Representative example of a single ROI imaged at baseline (**d1**) and on follow-up days **d2–d4** (cumulative comparisons relative to **d1** in **b–e**).**(a)** Maximum intensity projections (MIPs) of the two-photon microvascular stack across imaging days (field of view, ∼ 355 × 355 *µ*m). **(b)** Three-dimensional overlays of segmented baseline (gray) and follow-up (blue) vessels. **(c)** Three-dimensional renderings of local non-rigid displacement magnitude (*µ*m) mapped onto the vascular network. **(d)** Two-dimensional XY sections at a depth of 135.9 *µ*m showing the displacement magnitude map overlaid with the undeformed reference grid (black) and deformed grid (red). **(e)** Regional Jacobian determinant (J) calculated after Gaussian smoothing of the displacement components at σ = 22 *µ*m, displayed on a continuous scale centered at J = 1 (blue, J < 1; red, J > 1; gray, values near 1; calibration-derived category limits are applied in Figure 5).

Median Dice overlap increased from 0.250 (IQR 0.164–0.325) before registration to 0.617 (IQR 0.590–0.632) after rigid alignment and 0.845 (IQR 0.820–0.858) after combined rigid and nonrigid registration, the latter covering deformation (Figure 5a).

**Figure 5.**
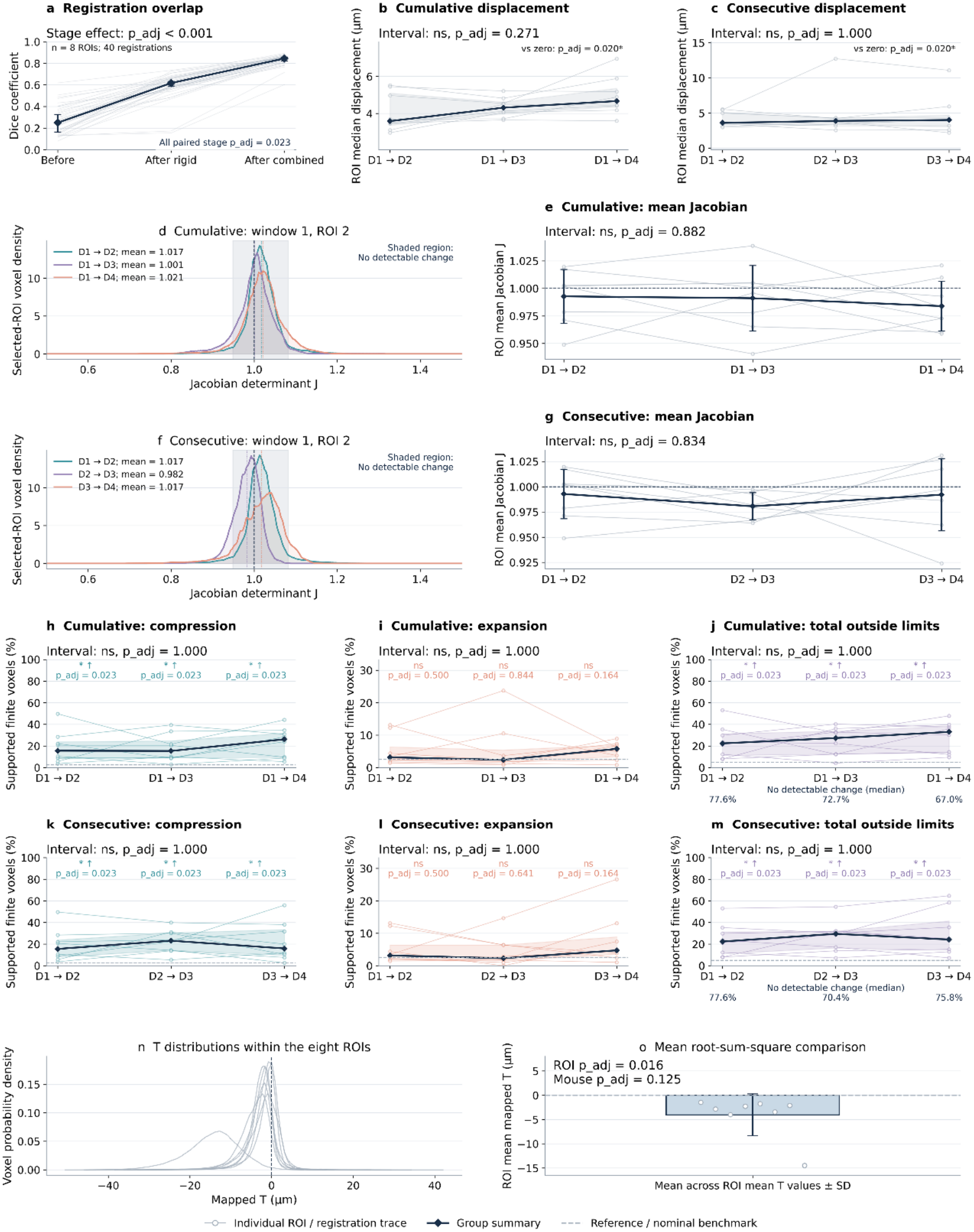
Longitudinal vascular alignment, residual displacement and regional Jacobian changes across imaging sessions. Analyses included eight ROIs from five mice, with Jacobians calculated after Gaussian smoothing of displacement components at σ = 22 *µ*m. Across panels, thin lines and open circles represent individual ROIs (or individual registrations in a), while navy markers with error bars or shaded bands show group summaries. **(a)** Dice overlap before registration, after rigid alignment, and after combined rigid and non-rigid registration (40 unique comparisons; group median and IQR across ROI medians). **(b, c)** Cumulative and consecutive residual displacement magnitudes (group median and IQR across ROI medians; “vs zero” indicates one-sided positivity tests). **(d, f)** Overlapping voxelwise Jacobian distributions for a representative ROI (window 1, ROI 2) across cumulative and consecutive intervals; colors identify intervals, dotted lines indicate interval-specific means, the dashed line marks *J* = 1, and the gray band marks the “no detectable change” range (0.95 ≤ *J* ≤ 1.08). (e, g) Group trajectories of ROI mean Jacobians (mean ± between-ROI SD; dashed line, *J* = 1). **(h–m)** Percentages of supported finite voxels classified as compression (*J* < 0.95), expansion *(J* > 1.08), or total outside-limit values for cumulative **(h–j)** and consecutive **(k–m)** comparisons (group median and IQR; dashed lines mark nominal benchmarks of 2.5% per tail and 5% combined). Median “no detectable change” percentages are annotated beneath j and m. **(n)** Voxelwise distributions of the mapped root-sum-square index, 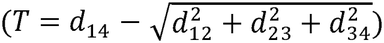, where d denotes residual displacement magnitude (*µ*m) sampled in the D1 coordinate frame (dashed line, *T* = 0). **(o)** Individual ROI mean T values with group mean ± SD (dashed line, *T* = 0), displaying ROI-level and five-mouse sensitivity results. Overall stage and interval effects were assessed using Friedman tests. Paired stage and benchmark comparisons used exact two-sided Wilcoxon signed-rank tests, and displacement positivity used one-sided exact sign tests. Benchmark *p*-values were Holm-adjusted across three intervals within each outcome and series; T tests were adjusted across mean and median outcomes. *p*_adj_ denotes Holm-adjusted *p*; * indicates *p*_adj_ < 0.05, ns indicates not significant, and upward arrows indicate values above the nominal benchmark. ROI-level inference is exploratory due to nesting within mice. Nominal benchmark significance does not establish motion above acquisition noise or validated biological volume change; *“no detectable change”* does not prove zero change, and T does not establish randomness or directional persistence.

Registration stage had a significant overall effect on Dice overlap (Friedman χ^2^(2) = 16.00, p < 0.001), and all three paired stage comparisons remained significant after Holm correction (adjusted p = 0.023). The five-mouse sensitivity analysis also detected an overall stage effect (p = 0.007), although its paired comparisons were nonsignificant after correction (adjusted p = 0.188).

The residual displacement magnitudes were 3.59 µm (IQR 3.36–5.09), 4.31 µm (IQR 3.97–4.61) and 4.67 µm (IQR 4.36–5.35) for cumulative D1–D2, D1–D3 and D1–D4 comparisons, respectively (Figure 5b). No overall interval difference was detected (Friedman χ^2^(2) = 4.00, raw p = 0.135; Holm-adjusted p = 0.271). There was also no overall difference detected across the consecutive intervals (χ^2^(2) = 0.00, adjusted p = 1.000) (Figure 5b,c).

### 4. Jacobian distributions and tissue deformation

The group mean Jacobian was close to unity across the eight ROIs in both cumulative and consecutive comparisons (Figure 5d–g). For cumulative D1–D2, D1–D3 and D1–D4 comparisons, mean Jacobians were 0.993 ± 0.024, 0.991 ± 0.030 and 0.984 ± 0.023, respectively. For consecutive D1–D2, D2–D3 and D3–D4 comparisons, the corresponding values were 0.993 ± 0.024, 0.981 ± 0.013 and 0.992 ± 0.036 (mean ± between-ROI SD; Figure 5e,g). No overall differences between intervals were detected in either series (Holm-adjusted Friedman *p* = 0.882 and *p* = 0.834, respectively). Mouse-level sensitivity analyses were also nonsignificant.

Despite group means close to unity, the Jacobian distributions in the selected ROI (window 1, ROI 2) showed local variation (Figure 5d,f). Applying the calibration-derived limits of *J* < 0.95 for compression and *J* > 1.08 for expansion classified voxels as compression, expansion, or no detectable change (Figure 5h–m).

Median compression percentages were 15.6%, 15.4%, and 26.2% for cumulative D1–D2, D1–D3, and D1–D4 comparisons, respectively, and 15.6%, 23.2%, and 16.0% for consecutive D1–D2, D2–D3, and D3–D4 comparisons (Figure 5h,k). Compression exceeded the nominal 2.5% benchmark at every interval (exact two-sided Wilcoxon signed-rank tests, Holm-adjusted *p* = 0.023 for each comparison).

Median expansion percentages ranged from 2.31% to 5.76% across the five distinct day-pair comparisons (Figure 5i,l). Expansion did not differ significantly from the nominal 2.5% benchmark at any interval (all Holm-adjusted *p* ≥ 0.164).

Median percentages classified as no detectable change were 77.6%, 72.7%, and 67.0% for the cumulative comparisons, and 77.6%, 70.4%, and 75.8% for the consecutive comparisons, respectively, as annotated beneath Figure 5j,m. These percentages were below the nominal 95% benchmark at every interval (Holm-adjusted *p* = 0.023 for each comparison). Benchmark comparisons remained exploratory because synthetic recovery-error calibration does not establish false-positive rates in independently acquired longitudinal images.

### 5. Displacement patterns across consecutive imaging intervals

The *T* index showed substantial within-ROI dispersion and a tendency toward negative values, consistent with partial cancellation of successive displacements relative to the root-sum-square benchmark. Mean *T* was negative in all eight ROIs, with a group mean of −4.04 ± 4.30 µm (mean ± between-ROI SD; Figure 5n,o). ROI mean *T* differed significantly from zero (two-sided exact Wilcoxon signed-rank test, raw *p* = 0.008, Holm-adjusted *p* = 0.016, correcting across mean- and median-*T* outcomes). Mouse-level sensitivity analyses were not significant (*n* = 5; Holm-adjusted *p* = 0.125 for both outcomes).

## 4. Discussion

We developed and validated a pipeline for the quantification of local displacement and deformation of the mouse cerebral microvasculature at the micrometer scale, based on longitudinal two-photon imaging. In healthy animals, in the first four days after cranial window placement, we observed regional displacements on the order of 4 µm per day, associated with detectable local volume changes. The serial displacement patterns suggest fluctuations around an equilibrium state, with a tendency for displacement in one time interval to be partially compensated during a subsequent interval. These findings provide an initial view of local structural changes in the healthy brain over time.

### 1. Methodological considerations

Our strategy uses the cerebral vasculature as a distributed structural reference for matching across longitudinal imaging sessions. Segmenting the vessels separates them from background noise before registration, making the analysis less vulnerable to session-to-session differences in fluorescence intensity, although the resulting displacement estimates remain dependent on segmentation quality. Converting the binary masks into signed distance fields further facilitates continuous registration of the sparse vascular network.

Our framework complements existing vascular analysis tools—including REAVER (Corliss et al., 2020), VesselVio (Bumgarner and Nelson, 2022), and VesSAP (Todorov et al., 2020), as well as whole-brain vascular graph methods (Kirst et al., 2020) and longitudinal vascular vectorization approaches (Mihelic et al., 2024). Whereas these methods quantify morphology, network organization, and remodeling, the present framework captures a complementary dimension: local displacement and deformation of corresponding vascular structures across sessions. Mihelic et al. (2024) provide a useful bridge between these approaches, as their longitudinal network analysis identifies tissue deformation as a potential contributor to observed vascular remodeling.

Validation with synthetic ground truth provided an objective reference for accuracy, rather than relying on visual plausibility alone. Similar errors across three different two-photon vascular networks support the robustness of the method to differences in vascular architecture. Synthetic deformations remain controlled representations, though, and do not reproduce every feature of biological remodeling, vessel disappearance, signal dropout, or abrupt local change.

Estimates of displacement were found to be reliable, as judged from the precision and accuracy found in the ground truth comparisons. The high reliability was also reflected by the Dice scores in the experimental data. The Jacobian determinant was more sensitive to noise because its calculation depends on spatial derivatives of the displacement field. Taking spatial derivatives of a discrete displacement field amplifies high-frequency noise, making unsmoothed, voxel-scale Jacobians uncertain.

We applied Gaussian smoothing to suppress part of this derivative-induced noise. This improved agreement with the ground truth, at the expense of spatial resolution. The resulting Jacobian should therefore be interpreted as a measure of regional volumetric strain at the selected analysis scale, rather than as a precise measurement for each individual voxel. At σ = 22 µm, the central 95% range of the Jacobian error was -0.051 to +0.082. The remaining asymmetry of this range indicates that expansion and compression still carry slightly different levels of uncertainty, with a more conservative threshold for expansion than for compression.

It should be pointed out that, since volume of the whole ROIs hardly changed, presence of regions with local compression implies the existence of regions with local expansion. Future work could further optimize the deformation analysis, rendering more narrow confidence intervals for volume changes.

### 2. Interpretation of vessel-supported displacement

A central consideration is the distinction between vessel-supported displacement and continuous parenchymal deformation. The distance fields are derived from vascular segmentation masks, and the displacement estimates are constrained by the vascular structures visible in the images. Between vessels, the displacement field is inferred from the available vascular information and the smoothness constraints of the registration.

The resulting field therefore reflects displacement and deformation of the (micro-)vasculature embedded within the neuropil. It does not provide a direct, voxel-level measurement of extravascular brain tissue motion. Capillaries are mechanically coupled to their surroundings, so their displacement is expected to involve deformation of adjacent tissue. Nevertheless, displacement within larger spaces without visible vascular structures remains less certain. Restricting analysis to a defined distance from vessels would help anchor the estimates to regions supported by vascular information.

### 3. Physiological interpretation

Relatively little is known about brain deformation and volume changes at the micrometer scale. Brain tissue is largely incompressible, meaning that volume cannot change in the absence of water movement at the boundaries (Franceschini et al., 2006; Goriely et al., 2015). Changes in local tissue volume are therefore expected to involve redistribution of water. In the current study, we observed local variation in Jacobian estimates between days in the absence of an experimental intervention. We speculate that these changes reflect physiological variation associated with transvascular transport and interstitial or astrocytic water movement (Pham et al., 2024; Xiang et al., 2023). Metabolic water production represents another potential source of brain water, although its contribution to local volume changes remains uncertain (Hvass et al., 2026).Changes in brain volume have been reported across the day using MRI. In a repeated-imaging study, Murata et al., 2024 observed an average morning-to-evening decrease of approximately 0.62% in gray matter volume. At a smaller spatial scale, Deng et al., 2026 observed changes in cortical astrocyte volume across sleep and wake states and in response to neuronal stimulation. It is conceivable that smaller tissue regions experience larger relative fluctuations than those detected at the MRI scale. In our data, regions classified as local expansion and compression were observed within the imaged regions. At the same time, mean Jacobians across the ROIs remained close to one between days, suggesting relatively small overall volume changes. This observation is consistent with local redistribution within the imaged regions, although the underlying mechanism remains to be established.

### 4. Value for future studies

A large body of literature has addressed brain swelling and its consequences at the macroscopic level in acute ischemic stroke, traumatic brain injury, and intracerebral hemorrhage. Clinical imaging studies have linked measures of swelling, including cerebrospinal fluid displacement, compression of brain structures, and perihematomal edema growth, to unfavorable outcomes (Bui et al., 2024; Harder et al., 2023; Samarasekera et al., 2026). More localized deformations beyond physiological fluctuations might occur in these conditions in the acute phase and contribute to tissue and vascular injury.

In initial pilot experiments, we observed larger deformations in a mouse transient middle cerebral artery occlusion model (data not shown). These observations contributed to the development of the current analysis pipeline. The present work provides a starting point for investigating under which conditions changes beyond physiological fluctuations occur and what their causes and consequences are. Applications to stroke and traumatic brain injury would allow examination of local deformation alongside vascular and tissue injury.

The displacement field allows additional analyses, including shear deformation. As with the Jacobian, shear depends on spatial derivatives and would require separate validation before biological interpretation.

### 5. Limitations

Several limitations should be considered. First, two-photon microscopy samples a restricted cortical volume with signal quality decreasing at greater depths, and the cranial-window preparation, modest number of animals, and inclusion of only female mice limit generalizability to the whole brain and prevent assessment of potential sex-related differences in baseline tissue dynamics. Combining two-photon imaging with MRI, which captures whole-brain deformation at lower spatial resolution, would allow deformation to be studied across a broader range of spatial scales. In addition, because baseline imaging was performed the day after cranial-window implantation, acute post-surgical tissue settling or mild local inflammation during days 1–4 may have contributed to the observed displacements; however, the consistently negative T values argue against continuous, unidirectional post-surgical drift or swelling.

Second, estimation of deformation in the extravascular space relies on vascular displacement and interpolation between vascular structures. Adding a second, extravascular marker would improve the analysis, although selecting an appropriate marker is not straightforward because pericytes, astrocytes, microglia, and neurons can move or remodel independently of overall tissue displacement.

Third, session-to-session changes in imaging quality and resulting segmentation errors propagate through the analysis. Variations in optical clarity, scar tissue, vessel labeling, signal loss, and depth coverage can alter apparent network availability independently of true tissue deformation. Where capillaries are visible in one session but absent in another, or in regions with sparse vascular information, the registration has less information to establish correspondence. Axial uncertainty and differences in Z coverage require particular attention when comparing volumes across sessions.

Although using median displacement reduces the influence of extreme estimates on regional summaries, it does not correct underlying registration errors; registration quality should therefore be assessed before interpreting the displacement field.

Finally, because the Jacobian depends on spatial derivatives, it is more sensitive to displacement error than displacement magnitude itself. Smoothing improves agreement with ground truth at the expense of spatial resolution, and the calibrated limits reflect uncertainty for the tested synthetic deformations rather than universal limits for all biological conditions.

## 5. Conclusion

We presented and validated an automated computational framework for measuring continuous three-dimensional microvascular displacement and regional deformation in longitudinal two-photon microscopy. By converting binary vascular segmentations into signed distance fields, the framework provides spatial information for non-rigid registration of sparse vascular networks. A preceding rigid registration step accounts for translations and rotations associated with animal repositioning.

Validation against known three-dimensional deformations established micrometer-scale displacement accuracy and characterized differences in error across spatial axes. Gaussian smoothing reduced noise in the spatial derivatives used to calculate the Jacobian determinant, enabling the interpretation of regional volume changes at a defined analysis scale. Applied to cranial-window imaging over four consecutive days, the framework detected local displacement and regional volume changes in healthy animals.

This automated tool provides a basis for monitoring microvascular displacement and deformation across imaging sessions and for studying how these patterns change in conditions such as ischemic stroke. Estimates of extravascular deformation and regional volume change should be interpreted in relation to the available vascular information and the limits established by validation.

## Declaration of generative AI and AI-assisted technologies in the manuscript preparation process

During the preparation of this work, the authors used Gemini to assist with language and manuscript editing. After using this tool, the authors reviewed and edited the content where needed and take full responsibility for the content of the published article.

## Authorship contribution statement

**Yusef Jondiah:** Conceptualization, Methodology, Software, Validation, Formal analysis, Investigation, Data curation, Visualization, Writing – original draft, Writing – review & editing. **Moeed Khokhar:** Data curation, Writing – review & editing. **Kevin Mol:** Writing – review & editing. **Paul Bloemen:** Methodology, Software, Writing – review & editing. **Inge Mulder:** Conceptualization, Methodology, Resources, Supervision, Project administration, Funding acquisition, Writing – review & editing. **Ed van Bavel:** Conceptualization, Methodology, Supervision, Funding acquisition, Writing – review & editing.

## Acknowledgments

This study was primarily supported by the Dutch Heart Foundation and the Brain Foundation Netherlands through CONTRAST 2.0 (01-002-2022-0126) with additional unrestricted funding from Stryker, Medtronic, and Penumbra. It was conducted in collaboration with and supported by the Dutch CardioVascular Alliance. Additional support was provided by the Amsterdam Cardiovascular Sciences Equipment Calls 2021 and 2023 (to I.A.M.), the Dutch Heart Foundation (grant 03-006-2021-T019 to I.A.M.), and ZonMw (VENI grant 09150162410015 to I.A.M.). The funding sources had no involvement in the study design; in the collection, analysis, and interpretation of data; in the writing of the report; or in the decision to submit the article for publication.

## Notes

https://github.com/yusefjondiah-create/3d_microvascular_displacement

### Competing Interest Statement

The authors have declared no competing interest.

